# Experimental evolution of halophiles: rapid divergence along a multidimensional niche

**DOI:** 10.64898/2026.12.11.773414

**Authors:** Maria Kalambokidis, Nahui Olin Medina-Chávez, Caleb M. Smithberg, Michael Travisano

## Abstract

Niche theory underpins key eco-evolutionary processes, yet the nature and rate at which a species’ niche breadth shifts remains largely unknown. In particular, it is unclear whether adaptation will lead to associated tradeoffs versus improvements in novel environments, as well as how these responses are correlated among niche axes. Here, we explored multidimensional niche breadth evolution among extremophiles, where tradeoffs are salient yet lack empirical investigation. To assess the generality of niche shifts, we propagated a halophilic archaeon (*Halobacterium salinarum*) and bacterium (*Salinibacter ruber*) separately in rich and poor media for 60 generations and measured associated changes across novel conditions. We found that niche breadth evolution is rapid and highly divergent among taxa. Multidimensional tradeoffs emerged for bacterial populations, whereas pleiotropic improvements were observed for archaeal lineages and measured primarily along a resource axis. In both cases, the largest fitness changes were documented in novel environments, demonstrating that pleiotropic effects often do not match in magnitude the adaptive response. By comparing across taxa and niche dimensions, we found that changes in niche width were parallel, despite divergence in niche breadth shape. Ancestral niche breadth appears to underlie these instances of divergence versus parallelism, providing a predictive lens for anticipating pleiotropy.

## I. Introduction

Life on Earth is remarkably diverse, adapting to a wide range of conditions, from the scorching heat of deserts to the crushing depths of the ocean floor. Extremophiles defy prior expectations by thriving in environments that were once considered inhospitable for life (Kohli et al. 2020). Adaptation within extreme conditions, however, often corresponds with complex tradeoffs, given inherent constraints on energy and resource availability (Rampelotto 2013; Mauro and Ghalambor 2020). Allocation of resources for a particular cellular function, such as heat resistance, may result in fitness tradeoffs and corresponding niche shifts at other temperatures (Levins 1968). Extremophiles, which not only tolerate but *require* extreme variables, demonstrate how a species’ niche breadth (i.e. the range of conditions defining its niche (Sexton et al. 2017)) may itself evolve as a consequence of local adaptation.

Niche theory underpins several eco-evolutionary processes, including convergence, divergence, and ecological specialization (Elton 1927; Grinnell 1917; Hutchinson 1957; Qiao et al. 2016), yet the nature and rate at which a species’ niche breadth shifts remains largely unknown (Sexton et al. 2017; Bennett & Lenski 2007). Central to niche breadth evolution is the concept of dimensionality, where a confluence of ecological variables shape fitness curves over environmental gradients (Hutchinson 1957; Lynch and Gabriel 1987). This multidimensional spectrum may be distributed among a larger or narrower portion of the environment depending on niche specialization, with generalists retaining a similar fitness across multiple environments and specialists maximizing fitness in one (Sexton et al. 2017).

There are two prevailing perspectives for how adaptation may shape a species’ niche breadth. The first expectation is that adaptation in one context results in fitness tradeoffs in a novel environment, either due to the cumulative effects of drift or as a pleiotropic consequence of beneficial mutations in the selective environment (Levins 1968; Travisano and Lenski 1996; Lang et al. 2009). Alternatively, adaptive changes in traits may systematically improve fitness in both selective and novel environments, particularly if the environments are functionally similar (Travisano and Lenski 1996; Jerison et al. 2020). So far, the vast majority of studies on niche breadth evolution have been observational or comparative, which severely limits our ability to distinguish among these possibilities without knowledge of an ancestral state (Reznick 1985; Bennett and Lenski 2007). For extremophiles, where limited resources are allocated for strategies to overcome environmental stressors, the emergence of fitness tradeoffs is expected to be particularly salient, yet our understanding of tradeoffs is almost exclusively based on evolution in non-extreme environments. This noticeable gap extends in particular to the Archaea domain, which is paradoxically both the main group to thrive in extreme environments and the least-studied experimentally (Rampelotto 2013; Rampelotto 2024; Medina-Chávez and Travisano 2022). What is more, niche dimensionality highlights that neither the drivers nor the consequences of adaptation are commonly univariate – even adaptation to a particular stressor is constrained by other abiotic and biotic factors (Tobler et al. 2018; Jayasingh et al. 2023), with the complexity of environmental components shaping life-history traits, ecological interactions, and evolutionary tradeoffs (Snell-Rood et al. 2015; Jeyasingh and Weider 2005; Jayasingh et al. 2023). In this study, we explored the intersection of these gaps in knowledge by experimentally evolving halophilic species of Archaea and Bacteria in two high-salinity environments and measuring corresponding shifts in their multidimensional niche breadth.

Since parallel adaptive responses in one environment may cause divergent shifts in niche breadth, we chose two species which are highly convergent phenotypically yet distinct phylogenetically, allowing for the possibility that disparate outcomes may only be observed in novel environments. Both of the species used, an archaeon, *Halobacterium salinarum*, and a bacterium, *Salinibacter ruber*, are commonly found in salt-saturated environments, representing the upper limit for adaptation at high salinity (Oren 2013). The two red-pigmented species are remarkably similar, utilizing the same “salt-in” strategy to combat osmotic stress and exhibiting convergence at both the physiological and molecular levels, while phylogenetically belonging to separate domains (Kunka et al. 2020; Oren 2013). Following selection in rich and poor environments, we investigated their niche breadth evolution from three perspectives, adopting a similar conceptual framework as Bennett and Lenski (2007):

i. Generality (within-taxa); Does selection in each environment correspond with a significant loss or gain of fitness in the non-selective environment?
ii. Universality (between-taxa); Do bacterial and archaeal lineages differ in their responses to selection and corresponding shifts in niche breadth?
iii. Dimensionality; Are the adaptive consequences of selection in each environment the same across niche dimensions?

Previous work with laboratory microbial populations have leveraged high degrees of replication to demonstrate the stochasticity and complexity of byproduct effects (Ostrowski et al. 2005; Bennett and Lenski 2007; Lee et al. 2009; Jasmin and Zeyl 2013; Rodríguez-Verdugo et al. 2014; Leiby and Marx 2014; Jerison et al. 2020). Unlike most comparative field studies, however, experimental investigations of adaptive consequences have mostly involved single-species systems (e.g. *Escherichia coli*, *Saccharomyces cerevisiae*, or other mesophiles). As a result, it is difficult to make conclusions about the generality versus universality of pleiotropic effects, particularly among halophiles. Here, we employ a comparative experimental approach by incorporating replicated populations in two different “home” environments across two domains.

We find significant divergence in niche breadth evolution among bacterial and archaeal lineages. Fitness tradeoffs rapidly emerge for bacterial populations, whereas fitness gains are observed for archaeal populations in novel environments, particularly for archaeal lineages selected in the poor environment. This effect is not only observed in the two selective and non-selective environments but also across a range of resources, where tradeoffs (for *S. ruber*) and pleiotropic improvements (for *H. salinarum*) are demonstrated along a gradient of resource abundances. Selection history also shapes fitness along a salinity gradient for bacterial but not archaeal populations, indicating that several components of the environment shaped adaptation for *S. ruber*, while niche breadth evolution for *H. salinarum* was largely shaped by resource availability. Together, these results demonstrate that the multidimensional nature of a niche is central to understanding the drivers and consequences of adaptation in extremely high-salinity conditions. While the two species have a similar ancestral fitness in either environment (and therefore coexist in natural settings (Oren 2013)), we find that their ancestral niche breadths are indicative of specialist and generalist strategies for bacterial and archaeal populations, respectively, underscoring how knowledge of a species’ niche breadth may provide predictive power in anticipating its evolution.

## II. Materials and Methods

### (a) Strains and ancestral isolates

Two ATCC halophilic strains were used, an archaeon *Halobacterium salinarum* (Harrison and Kennedy) Elazari-Volcani 19700, and a bacterium *Salinibacter ruber* (Anton et al.) BAA-605. For initial reactivation, each strain was grown in its respective media, according to ATCC standards – ATCC 213 media for *H. Salinarum* and ATCC 2402 media for *S. ruber*. Incubation was held at 37°C for both strains, and liquid cultures were agitated at 250 rpm.

Four clonal populations were established from single colonies for each strain on their respective media plates, identifiable after 10 days for *H. salinarum* and 14 days for *S. ruber*, resulting in a total of eight clonal populations (4 archaeal isolates , 4 bacterial isolates). Following isolation, each population was grown once and then partitioned; an aliquot was cryopreserved with 25% glycerol and stored at -80°C (designated as ancestral populations), and another aliquot established the selection lines, afterwards designated as derived populations.

### (b) Environments: media composition

To explore the generality of niche breadth evolution, we used both medias (ATCC 213 and ATCC 2402) as selective environments. We designated ATCC 213 media as “rich” media, due to the high amount of yeast extract and the presence of tryptone, commonly used as a nitrogen source, media composition [per liter]: 250 g NaCl, 10 g yeast extract, 2.5 g tryptone, 10.0 g MgSO_4_ 7H_2_O, 5.0 g KCl, 0.2 g CaCl_2_ 2H_2_O, and 20 g bacteriological agar (for plates). We assigned “poor” media to ATCC 2402, media composition [per liter]: 195 g NaCl, 1.0 g yeast extract, 49.5 g MgSO_4_ 7H_2_O, 5.0 g KCl, 1.25 g CaCl_2_ 2H_2_O, 34.6 g MgCl_2_ 6H_2_O, 0.625 g NaBr, 0.25 g NaHCO_3_, and 20 g bacteriological agar (for plates). Final pH was adjusted to 7.4 and 7.2, respectively.

Media components of each environment were classified into three groups for better characterization of the niche: *Salt* (NaCl), *Resources* (yeast extract and tryptone) and *Other Salts* (MgSO_4_ 7H_2_O, KCl, CaCl_2_ 2H_2_O, MgCl_2_ 6H_2_O, NaBr, and NaHCO_3_) (**Fig. 1**; Suppl. Table 1).

**Fig. 1.**
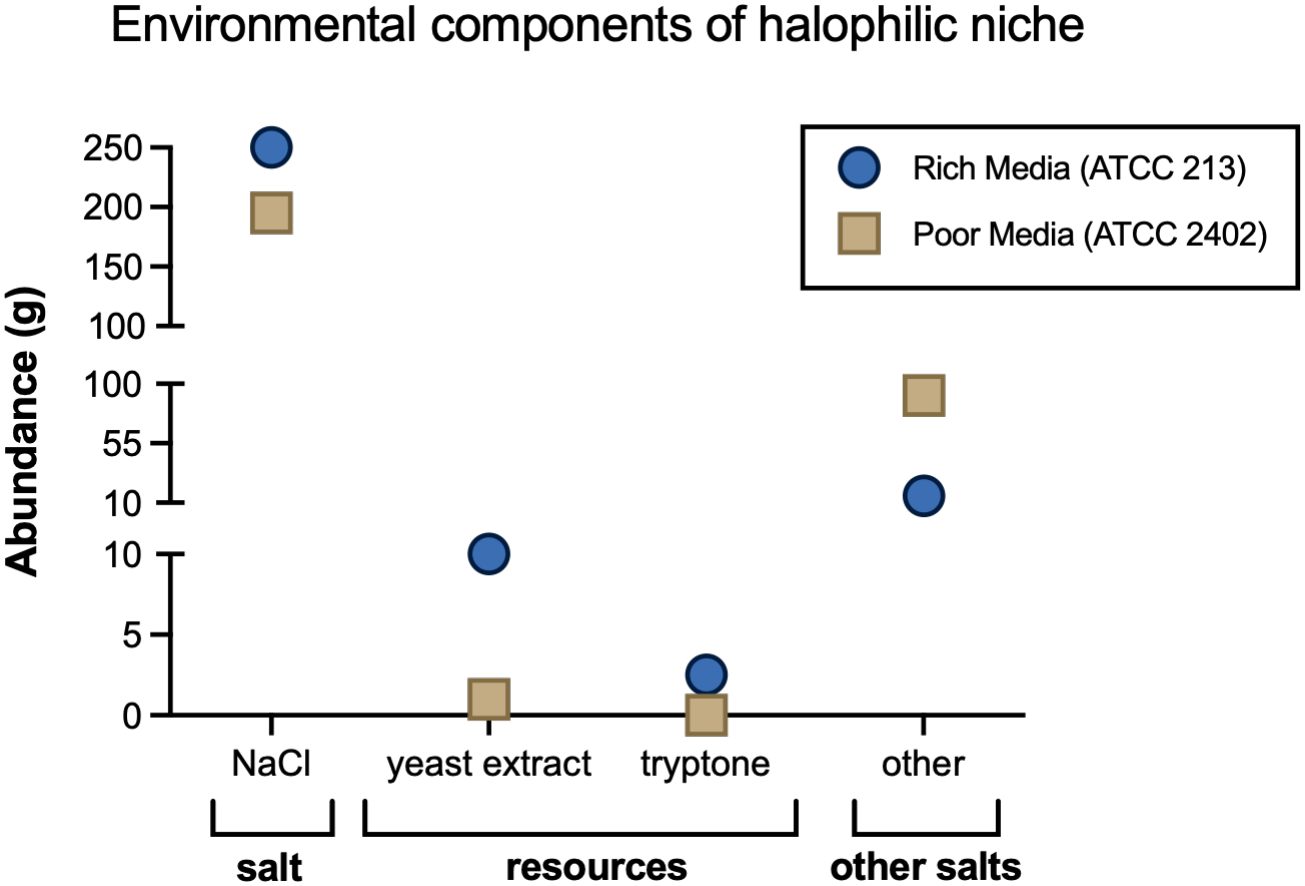
Abundance of salts and other resources in the rich and poor medias used during evolution experiment. Amounts given (in grams) are per one liter of water. Rich media (ATCC 213) contains higher concentrations of salt (NaCl) and resources (yeast extract and tryptone), compared to poor media (ATCC 2402), but lower concentrations of other salts (MgSO_4_*7H_2_O, KCl, CaCl_2_*6H_2_O, NaHCO_3_, and NaBr). Both *S. ruber* and *H. salinarum* grow significantly faster and reach higher population densities in rich media compared to poor media (see Fig. 3).

### (c) Experimental evolution

The eight clonal populations (4 archaeal and 4 bacterial) were each propagated in the two liquid environments, poor and rich media, for 10 transfers (∼ 60 generations). Each transfer was conducted during stationary phase, where 100μl of well-mixed culture was transferred into 6 ml of fresh media. Initial transfers in the rich media were conducted every 5 days, while transfers in the poor media were carried out every 20 days, in order to reach stationary phase (**Fig. 2**). After 4 transfers in poor media (80 days), corresponding to ∼ 24 generations, improved growth was observed for bacterial and archaeal populations selected in poor media, so their transfer interval was reduced by half to 10 days.

**Fig. 2.**
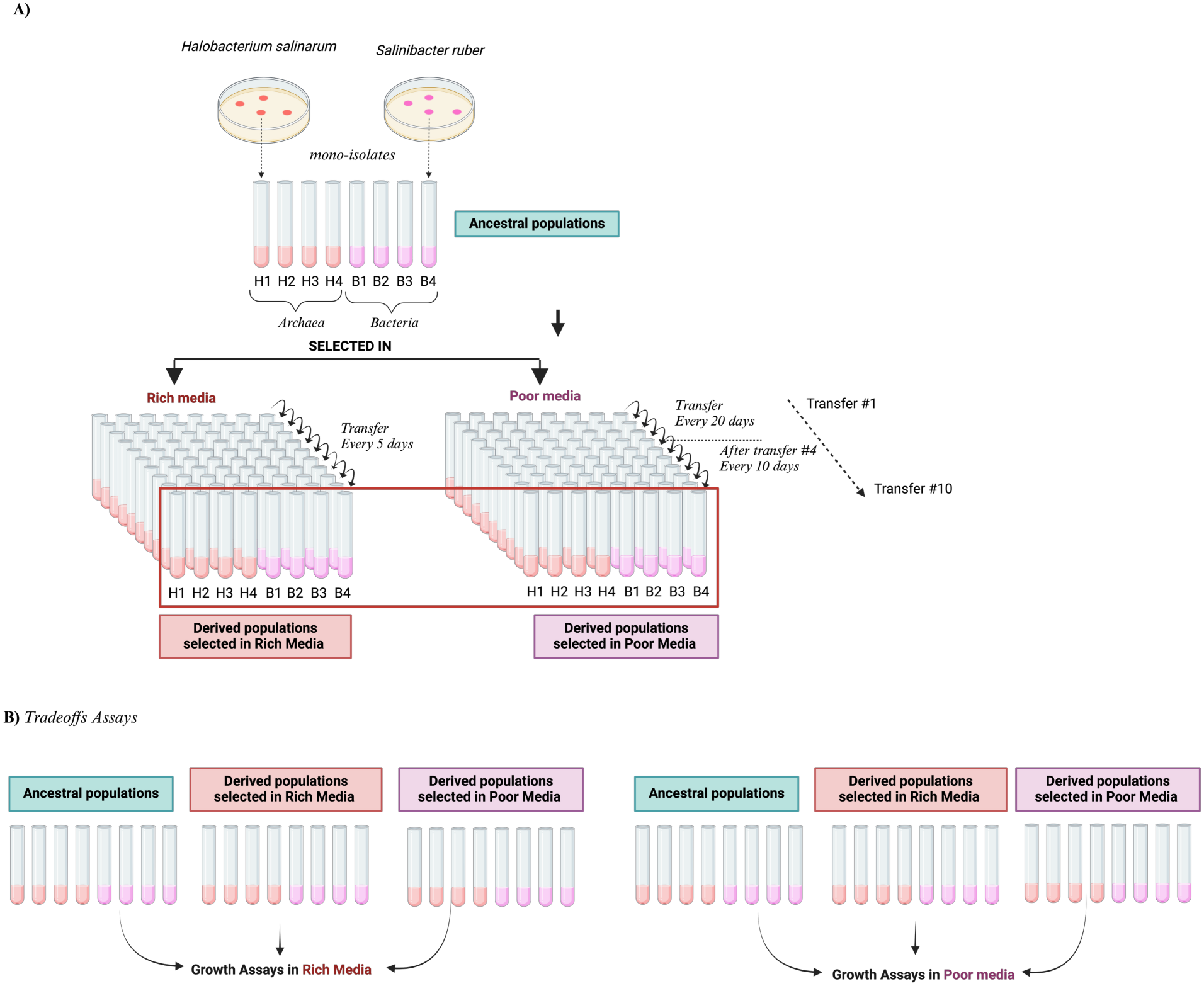
Experimental design for long-term evolution. Four clonal populations were each established for *H. salinarum* and *S. ruber* from individual colonies (ancestral populations) and subsequently propagated in rich (ATCC 213) and poor media (ATCC 2402) for 10 transfers (derived populations). Populations were transferred every 5 days in rich media and initially every 20 days in poor media before being reduced to 10 days after the first 4 transfers (**A**). All ancestral and derived populations were then grown in rich and poor media (4 replicates each) (**B**), their growth curves compared to assess growth in the selective and novel environments.

### (d) Growth assays

To determine if the populations had responded to selection in each environment – and whether adaptation corresponded with a tradeoff in the alternative media – we conducted growth assays for ancestral and derived populations in each media (**Fig. 2**). The high salt concentration in the media prevents standard use of a plate reader to measure the optical densities (OD_600_) of the growing culture, since the salt precipitates in the media following 48 hours of incubation even on a 48-well plate. Instead, we measured growth by destructively sampling from a series of inoculated tubes, ensuring sufficient time for populations to reach stationary phase prior to salt precipitation. Measurements were carried out daily for 5 days in rich media and every 48 hours for 11 days in poor media. Samples of 1 ml from the cultures were extracted from the tubes to assess growth via optical density (O.D.) measurements at 600 nm using a spectrophotometer (Cary 300 UV-Vis). Each sample measurement was performed three times to minimize variation due to sampling error.

### (e) Niche breadth experiments

#### Effects of resource abundance

All ancestral and derived populations reach significantly higher densities when grown in rich media, compared to poor media. Pilot testing indicated that this growth disparity may be attributed to the disparity of resource abundances between the two medias: rich media contains 10 g of yeast extract and 2.5 g of tryptone, while the poor media contains 1 g of yeast extract and no tryptone. To confirm this observation and disentangle the relative effects of yeast extract versus tryptone on population growth, we evaluated whether poor media supplemented with the same composition of resources from rich media could retrieve population densities found in the rich environment. We grew derived archaeal populations (4 replicates) in three different poor-based medias containing an additional 1) 9 g of yeast extract (10 g total) and 2.5 g of tryptone, 2) 9 g of yeast extract (10 g total) but no tryptone, and 3) only 1 g of yeast extract but 2.5 g of tryptone.

#### Evaluating niche breadth evolution across a resource gradient

Upon confirming that the significant growth disparity among populations grown in poor versus rich media can largely me attributed to the high concentrations of yeast extract present in the rich media, we created a resource gradient of rich media modified to contain 1, 3, 5, 7, 9, or 10 g of yeast extract and generated 5-day growth curves for all ancestral and derived populations along this gradient.

#### Effects of salinity at low resources

To determine how selection shaped the absolute edge of the populations’ niche breadth, we explored the effects of tryptone and salt in low-resource environments for all ancestral and derived populations. We modified the rich media to contain only 1 g of yeast extract (hence, “low-resources”) and included two conditions that contained 0 g of tryptone with either 195 g or 250 g of NaCl, as well as two conditions that contained 2.5 g of tryptone with either 195 g or 250 g of NaCl. These amounts were the equivalent abundances present in either of the two selective medias, representing all possible combinations of tryptone with sodium chloride at low resources, without the additional “other salts” present in the poor media. Growth curves were generated using our standard 5-day protocol (see below).

#### Evaluating niche breadth evolution across a salinity gradient

Since we observed the effects of selection in shaping each species’ niche breadth across a resource gradient, we investigated the possibility that salinity also contributed to their adaptation and therefore its effects could be observed at the edges of their niche breadth. To test this, we created salinity gradients at the lower and upper edges of the niche. Upon observing that sodium chloride concentrations had little effect on fitness at low resources, we decided to investigate the effects of salinity along the remaining environmental axis: concentration of “other salts.”

The poor media, which only has 1 g of yeast extract, no tryptone, and 195 g of NaCl (compared to 250 g in rich media), was considered near the lower edge of the niche. However, since it contains greater abundances of “other salts” than the rich media, we grew ancestral and derived populations in poor media whose composition of “other salts” was replaced with the composition present in rich media. By comparing their growth again in poor media, we were able to isolate the effects of these “other salts” based on selection history.

To contrast this outcome in the upper edge of the niche, we modified rich media to contain the equivalent abundance of NaCl present in poor media (195 g) and compared populations’ growth in this environment with growth in rich media with 250 g of NaCl. In doing so, we were able to elucidate the extent to which the tradeoffs and pleiotropic responses observed can be attributed to differences in salinity among the two selective environments and whether these responses were context-specific (i.e. dependent on background resource availability).

### (f) Growth and fitness measurements

As discussed, all growth curves were generated via inoculation of a series of tubes and destructively sampling 1mL from each tube daily to measure the optical density (OD_600_) of the population (3 measurements per tube). With the exception of the first experiment measuring growth in the two selective environments, all subsequent growth curves were generated over 5 days for all ancestral and derived populations (4 replicates per treatment). The area under the curve was used as a proxy for absolute fitness, and relative fitness was calculated as the fitness of the derived populations divided by the fitness of the ancestral populations.

Since archaeal populations selected in poor media paradoxically appeared to have a lower fitness in poor media compared to ancestors, we investigated the possibility that in this case optical density measurements may not be capturing changes in *competitive* fitness relative to ancestors, rather than *absolute* fitness. We therefore proceeded to measure the competitive fitness of the derived populations by generating growth curves for derived archaeal monocultures, ancestral archaeal monocultures, and 50% co-cultures in poor media. If the competitive fitness of derived populations remained unchanged (i.e. were neutral), we hypothesized that the fitness of the co-cultures would be similar to the average of the two monocultures individually. Calculations for the area under the curve were computed with GraphPad Prism (9.4.1), and all statistical analyses were carried out using JMP Pro 16.0.0.

## III. Results

### Emergence of tradeoffs is species-specific

Following selection in rich and poor media, growth curves were generated for each population in their selective and novel environments. As expected, the environment had a large effect on optical densities across treatments; populations grown in rich media yielded significantly higher densities compared to poor media, regardless of selection history (*p-value* <0.0001, nested ANCOVA, Suppl. Table 2). For bacterial populations, however, selection corresponded with significant tradeoffs in the novel environments. Specifically, populations selected in poor media reached lower densities when grown in rich media (*p-value* <0.001, ANCOVA, Suppl. Table 3) (**Fig. 3a**), while populations selected in rich media displayed lower densities when grown in poor media (*p-value* <0.0001, ANCOVA, Suppl. Table 4) (**Fig. 3b**), compared to ancestors and other selected populations. The rapid emergence of tradeoffs was therefore general across environments.

**Fig. 3.**
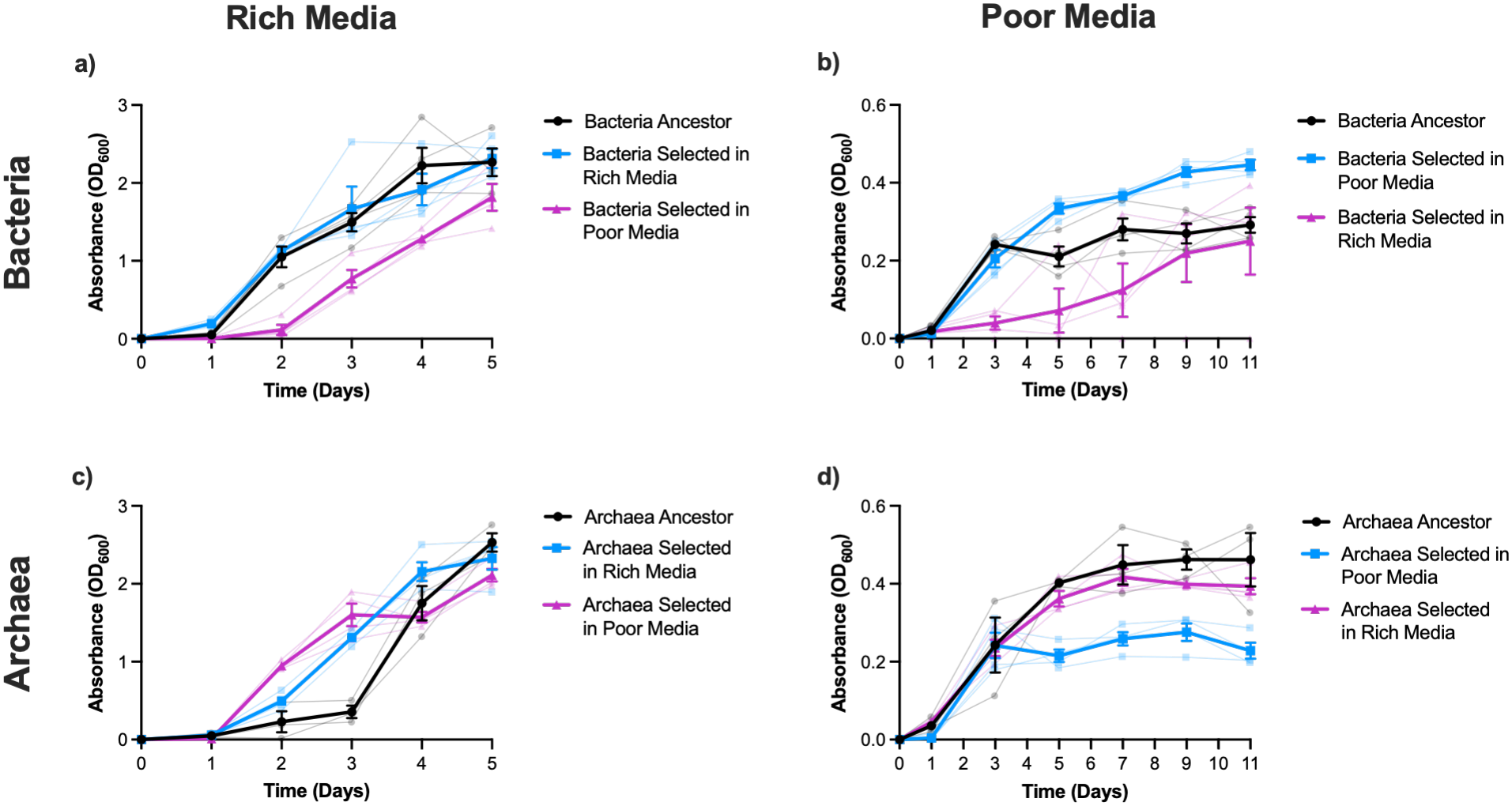
Growth curves for *S. ruber* and *H. salinarum* in rich and poor media. Optical densities of ancestral and selected populations were measured daily for five days in rich media for bacterial (**a**) and archaeal populations (**c**) and every 48 hours for eleven days in poor media for bacterial (**b**) and archaeal populations (**d**) (error bars ± SEM). The environment had a large effect on optical density, with populations grown in rich media yielding significantly higher densities compared to poor media for all treatments (*p-value* <0.0001, nested ANCOVA, Suppl. Table 1). In bacterial populations, selection in poor media resulted in significant growth tradeoffs in the non-selected environment, with populations selected in poor media reaching lower densities when grown in rich media (*p-value* <0.0001, ANCOVA, Suppl. Table 2) and populations selected in rich media having lower densities when grown in poor media (*p-value* <0.0001, ANCOVA, Suppl. Table 3), compared to ancestors and other selected populations. Optical density of archaeal populations also differed significantly by treatment in rich (*p-value* = 0.0205, ANCOVA, Suppl. Table 4) and poor (*p-value* <0.0001, ANCOVA, Suppl. Table 5) media but with different relative effects. Both selected populations grew faster in rich media, compared to ancestors, whereas archaeal populations selected in poor media reached lower densities than other populations even when grown in its selected environment. Overall, the effects of past selection differed significantly between bacterial and archaeal populations grown in rich (*p-value* <0.0001, nested ANCOVA, Suppl. Table 5) and poor (*p-value* <0.0001, nested ANCOVA, Suppl. Table 6) environments, indicating that the emergence of tradeoffs were not uniform across species.

For archaeal populations, densities also differed significantly by selection history in rich (*p-value* = 0.0205, ANCOVA, Suppl. Table 5) and poor (*p-value* <0.0001, ANCOVA, Suppl. Table 7) media, but their patterns of response diverged. All derived archaeal populations grew faster in rich media, compared to ancestors, yet populations selected in poor media reached lower densities compared to other populations when grown in the same poor environment (**Fig. 3cd**). We investigated this surprising outcome further and found that while the growth (as measured via optical density) had declined for archaeal populations selected in poor media, their competitive fitness compared to ancestors appeared to have improved, indicating that their response to selection was adaptive (**Fig. 4**). Overall, the repercussions of past selection were significantly different between bacterial and archaeal populations in both rich (*p-value* <0.0001, nested ANCOVA, Suppl. Table 6) and poor environments (*p-value* <0.0001, nested ANCOVA, Suppl. Table 7), indicating that the rapid emergence of trade-offs was not universal, but species-dependent. For bacterial populations, selection in one environment corresponded with lower growth in the novel environment, while archaeal populations selected in poor media exhibited pleotropic improvements in the rich environment.

**Fig. 4.**
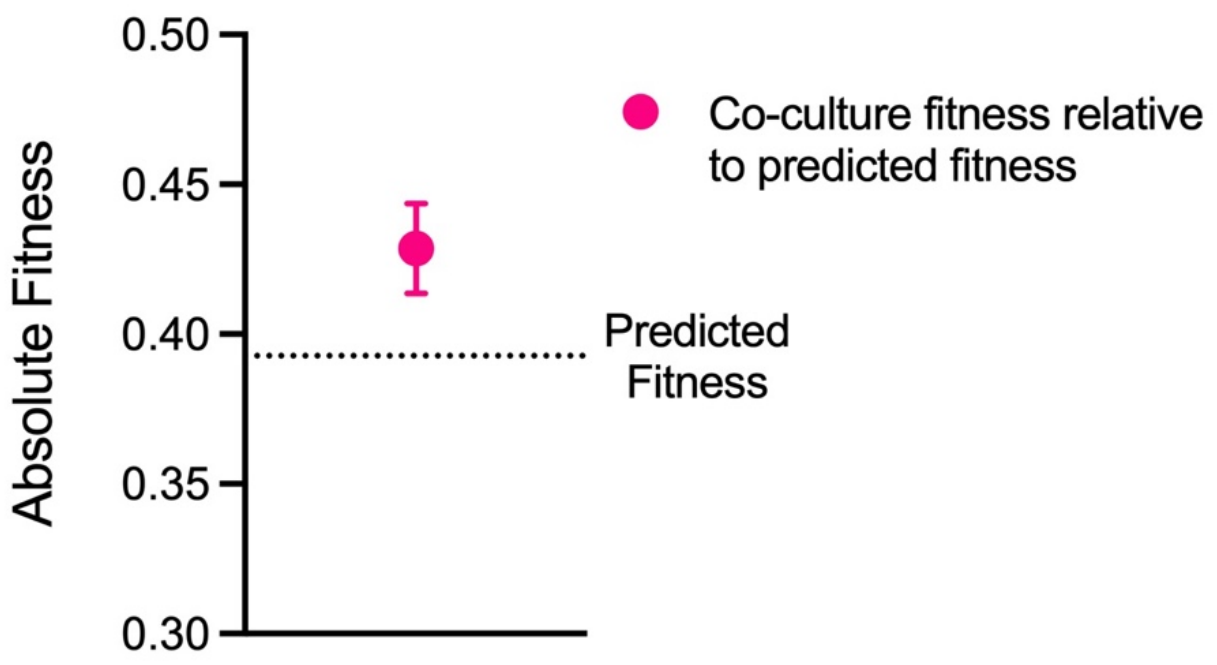
Co-cultures of archaeal ancestors and populations selected in poor media compared to their predicted fitness in poor media. Co-cultures were inoculated with 50% ancestral cultures and 50% derived cultures selected in poor media, along with monocultures of each (4 replicates) and grown for 5 days in poor media (error bars ± SEM). Predicted fitness assumes equal competitive fitness among the two populations (dotted line), hence deviation from the prediction indicates greater competitive fitness of one population compared to the other. Monocultures of *H. salinarum* selected in poor media were significantly different from the predicted fitness of co-cultures (*p-value* = 0.0214, one-way ANOVA, Suppl. Table 7) but not from the fitness of experimental co-cultures (*p-value* = 0.1764, one-way ANOVA, Suppl. Table 8), indicating a greater similarity between the cultures selected in poor media and the co-cultures, compared to ancestors. This result suggests that while selection in poor media appeared to decrease the absolute fitness of derived populations (see Fig. 3d), the competitive fitness of these populations did not decline and instead may have increased.

### Niche breadth evolution is multidimensional

To understand how selection in each environment corresponded with shifts in niche breadth, we conducted subsequent growth assays in a variety of novel media compositions. By isolating the effects of each environmental component, we aimed to elucidate whether adaptive consequences for each species were the same across niche dimensions.

#### Response to selection is observed across resource gradient

As discussed, all lineages reached significantly lower population densities when grown in the poor versus rich environment. We hypothesized that this growth disparity is due to the lower abundance of resources present in the poor media. To determine the limiting effects of each nitrogen source (i.e. yeast extract and tryptone), we modified the poor media to contain the equivalent abundances of these resources found in the rich media. We found that fitness differed significantly among treatments (*p-value* <0.0001, one-way ANOVA, Suppl. Table 10), indicating that both resources contribute significantly to population growth (**Fig. 5**). However, the largest growth disparities were observed in populations grown in media with high levels of yeast extract (10 g), compared to the low abundances found in poor media (1 g), regardless of the presence of tryptone, suggesting that the high concentrations of yeast extract largely drove the fitness benefits observed in rich media.

**Fig. 5.**
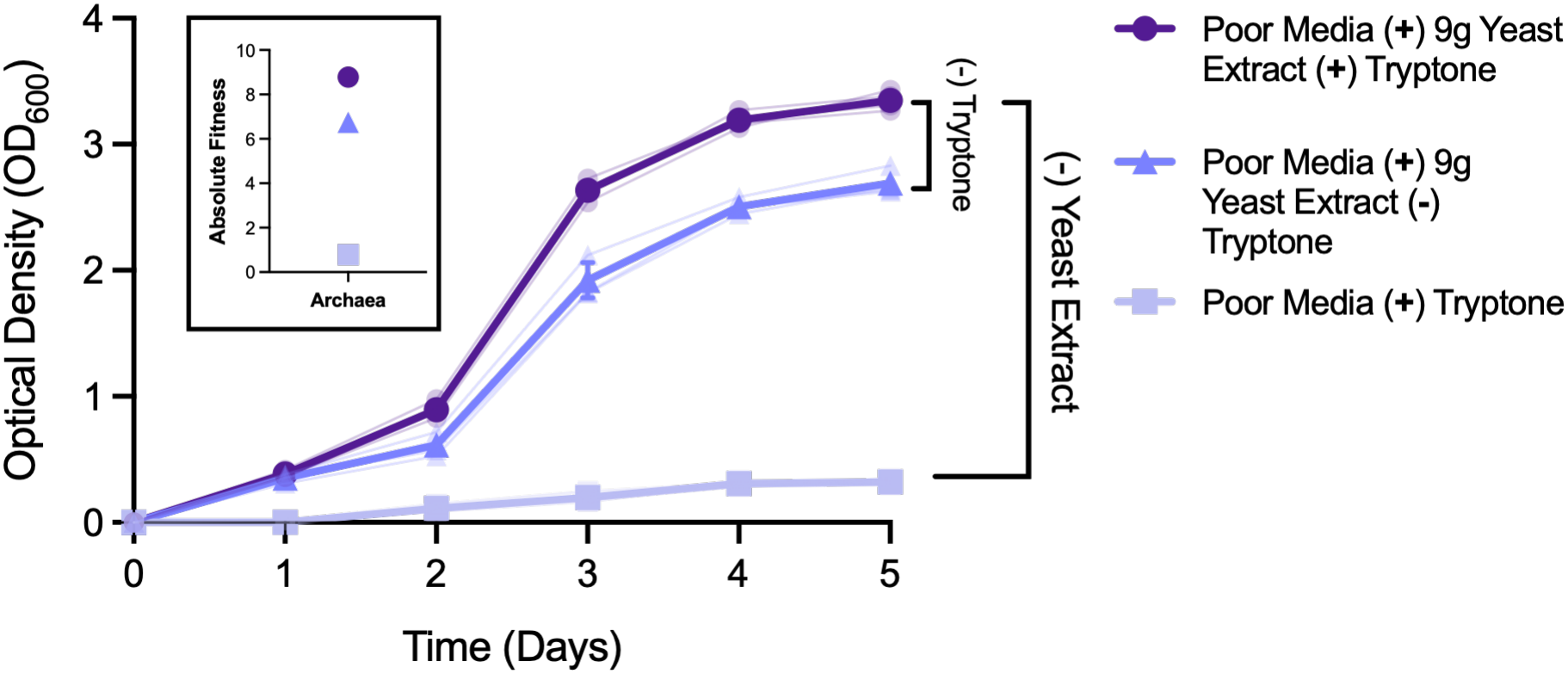
Growth curves and fitness values for archaeal populations grown in poor media with varying resources. Optical density was measured daily in four populations of *H. salinarum* selected in rich media for five days in poor media containing an additional 9g of yeast extract (10g total) and 2.5g of tryptone (**circles**), an additional 9g of yeast extract but no tryptone (**triangles**), and only 1g of yeast extract but 2.5g of tryptone (**squares**). Absolute fitness values were approximated as the area under the curve, shown in the lefthand box (error bars ± SEM). Fitness differed significantly among treatments (*p-value* < 0.0001, one-way ANOVA, Suppl. Table 9), with the biggest fitness difference observed between populations grown with 10g versus 1g of yeast extract. Tryptone alone was insufficient to achieve fitness levels comparable to those in rich media. Results indicate that the major growth differences observed between populations in rich and poor media can be attributed to the disparity in the amount of yeast extract present.

Given this result, we hypothesized that yeast extract abundance likely shaped adaptation in the two selective environments, the effects of which may be observed across a range of resource levels. To test whether selection shaped the niche breadth of each lineage along this dimension, we measured the absolute fitness of each ancestral and derived population across a gradient of yeast extract abundances (i.e. rich media modified to contain 1, 3, 5, 7, 9, and 10 g of yeast extract) (**Fig. 6**). We found that fitness values differed significantly among ancestral and selected populations across this gradient for both bacteria (*p-value* <0.0001, nested ANOVA, Suppl. Table 11) and archaea (*p-value* <0.0001, nested ANOVA, Suppl. Table 12), indicating responses to selection. Interestingly, the same divergence between taxa observed previously is also evident across this range of resources. For populations selected in poor media, the relative fitness values compared to ancestors differed significantly between bacterial and archaeal populations (*p-value* <0.0001, one-way ANOVA, Suppl. Table 13), whereas the relative fitness of populations selected in rich media were not significantly different between taxa (*p-*value = 0.1150, one-way ANOVA, Suppl. Table 14). These results indicate that bacterial populations selected in poor media not only experienced fitness tradeoffs in the rich environment but also across a range of resources, compared to ancestors. Likewise, bacteria selected in the rich environment not only have a higher fitness in their selective environment, compared to ancestors, but also across a range of intermediate resource levels. In contrast, both of the selected archaeal populations have higher absolute fitness values than ancestral populations along this gradient. Together, these results suggest that each species’ response to selection corresponds with shifts in the resource dimension of their niche breadth.

**Fig. 6.**
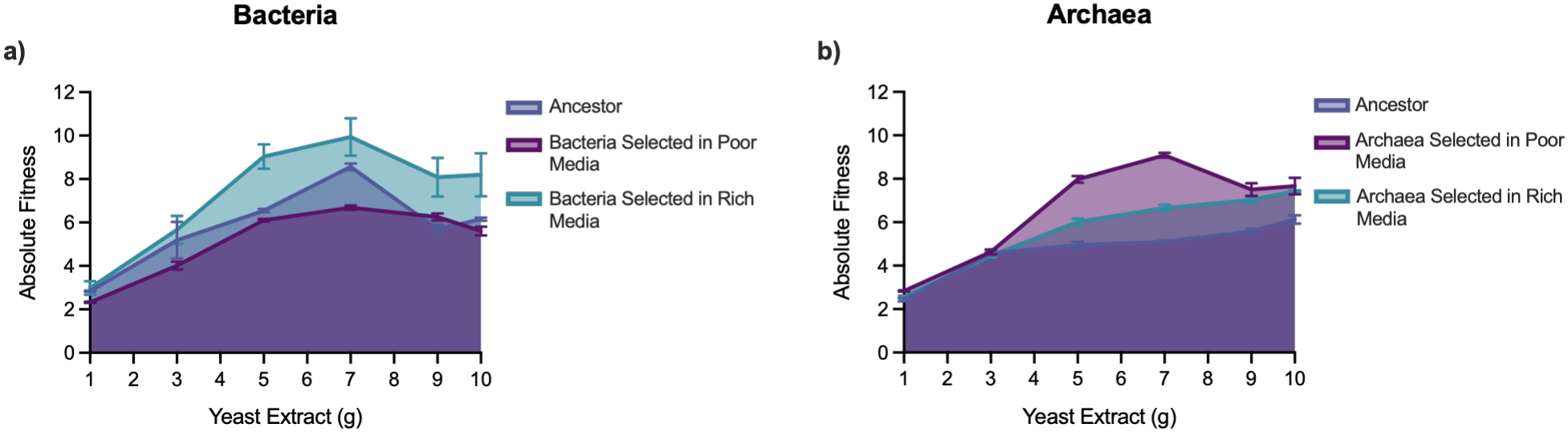
Absolute fitness values for archaeal and bacterial populations across a gradient of yeast extract abundance. Absolute fitness was determined from growth curves measured over five days, with four populations per treatment, in rich media modified to contain 1, 3, 5, 7, 9, or 10 grams of yeast extract for *S. ruber* (**a**) and *H. salinarum* (**b**) (error bars ± SEM). Fitness values differed significantly among ancestral and selected populations across the yeast extract gradient for both bacterial (*p-value* <0.0001, nested ANOVA, Suppl. Table 10) and archaeal (*p-value* <0.0001, nested ANOVA, Suppl. Table 11) populations, indicating responses to selection. Relative fitness values compared to ancestors differed significantly between bacteria and archaea for populations selected in poor media (*p-value* <0.0001, one-way ANOVA, Suppl. Table 12) but not for populations selected in rich media (*p-*value = 0.1150, one-way ANOVA, Suppl. Table 13). These results suggest that fitness tradeoffs emerged for bacterial populations selected in poor media, where these populations have lower fitness values across varying resource levels compared to ancestors, but archaeal populations selected in poor media manifest higher relative fitness values across the same gradient. Populations selected in rich media, however, exhibit parallel responses to selection across taxa, with both selected populations having higher fitness measures relative to ancestors. The nature of the fitness tradeoffs and pleiotropic responses to selection observed in rich and poor media (see Fig. 1) span a range of non-selected environments.

Moreover, while the ancestral fitness of *H. salinarum* and *S. ruber* are very similar at high and low resources (i.e. the same resource levels present in the rich and poor environments), the shape of their ancestral niche breadth differs across this gradient (*p-value* <0.0001, nested ANOVA, Suppl. Table 15). The fitness of archaeal ancestors generally increases with higher resource levels (*p-value* <0.0001, linear regression, Suppl. Table 16) (**Fig. 6b**), whereas bacterial ancestors experience a higher fitness at intermediate abundances of yeast extract, compared to the upper and lower edges of the niche (*p-value* <0.0001, linear regression, Suppl. Table 17) (**Fig. 6a**). This preexisting difference in their niche breadth helps explain the divergent consequences of their selection, which we discuss below.

#### Parallel synergistic effects emerge at edge of the niche

Having observed shifts in niche breadth along a resource gradient, we explored whether the effects of selection extended to the edge of the species’ niche. To do this, we grew all populations in low-resource environments (1 g of yeast extract) either with or without the levels of NaCl and tryptone present in poor and rich media (195 g NaCl, 0 g tryptone; 250 g NaCl, 2.5 g tryptone, respectively), creating all possible combinations to isolate their effects. We found that the absolute fitness of populations differed significantly by the amount of salt and tryptone present (*p-value* <0.0001 [for both factors], two-way nested ANOVA, Suppl. Table 18), with the effects of salt changing depending on tryptone presence (*p-value* <0.0001, two-way nested ANOVA, Suppl. Table 18) (**Fig. 7**). Selection history, however, did not result in significant fitness differences among the two species (*p-value* = 0.0615, two-way nested ANOVA, Suppl. Table 18). These results indicate that selection resulted in parallel fitness effects in low-resource environments, with all populations exhibiting a non-additive increase in fitness when grown with high salt and tryptone.

**Fig. 7.**
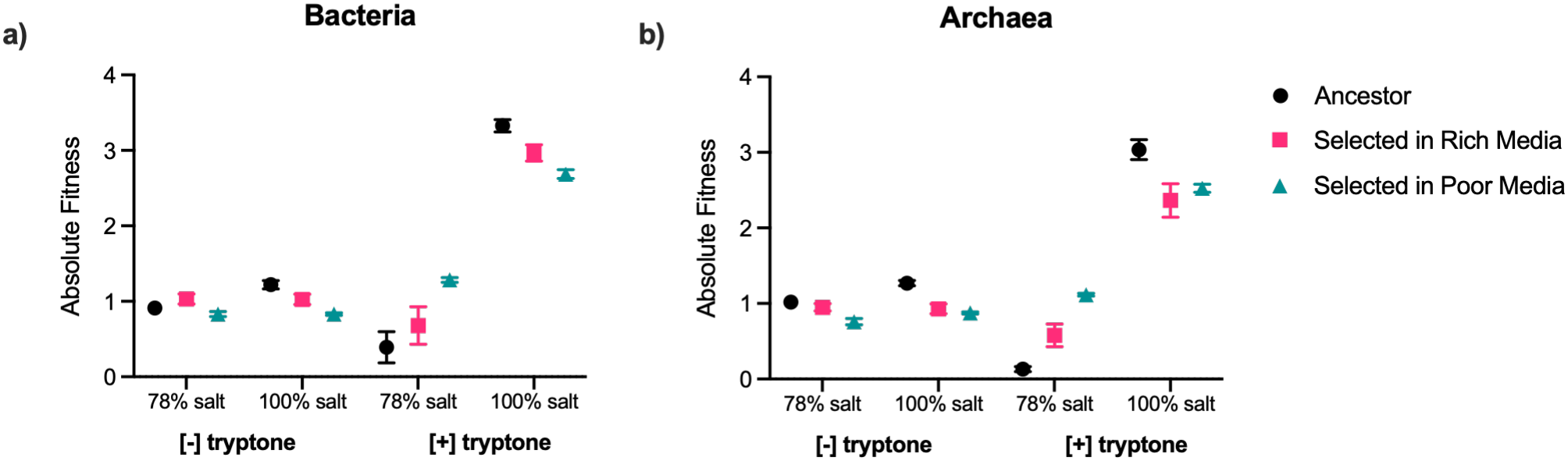
Absolute fitness of bacterial and archaeal populations grown in low-resource environments. Ancestral and selected populations (four replicates each) of *S. ruber* (**a**) and *H. salinarum* (**b**) were grown for five days in low-resource media (1g of yeast extract) and varying levels of NaCl (195g [78%] or 250g [100%]) and tryptone (0g [-] or 2.5g [+]) (error bars ± SEM). Absolute fitness of populations differed significantly by the amount of salt and tryptone present (*p-value* <0.0001 [for both factors], two-way nested ANOVA, Suppl. Table 17), with the effects of salt changing depending on tryptone presence (*p-value* <0.0001, two-way nested ANOVA, Suppl. Table 17). Selection history did not result in significant fitness differences among bacterial and archaeal populations (*p-value* = 0.0615, two-way nested ANOVA, Suppl. Table 17), indicating parallel fitness effects, including a non-additive effect of 100% salt with tryptone.

#### Selective consequences diverge along salinity gradient

To complete our investigation of multidimensional niche breadth evolution, we examined the effects of selection on fitness at varying salt compositions. In particular, we created salinity gradients in both rich and poor media with salt abundances corresponding to each selective environment (see methods) (**Fig. 8**).

**Fig. 8.**
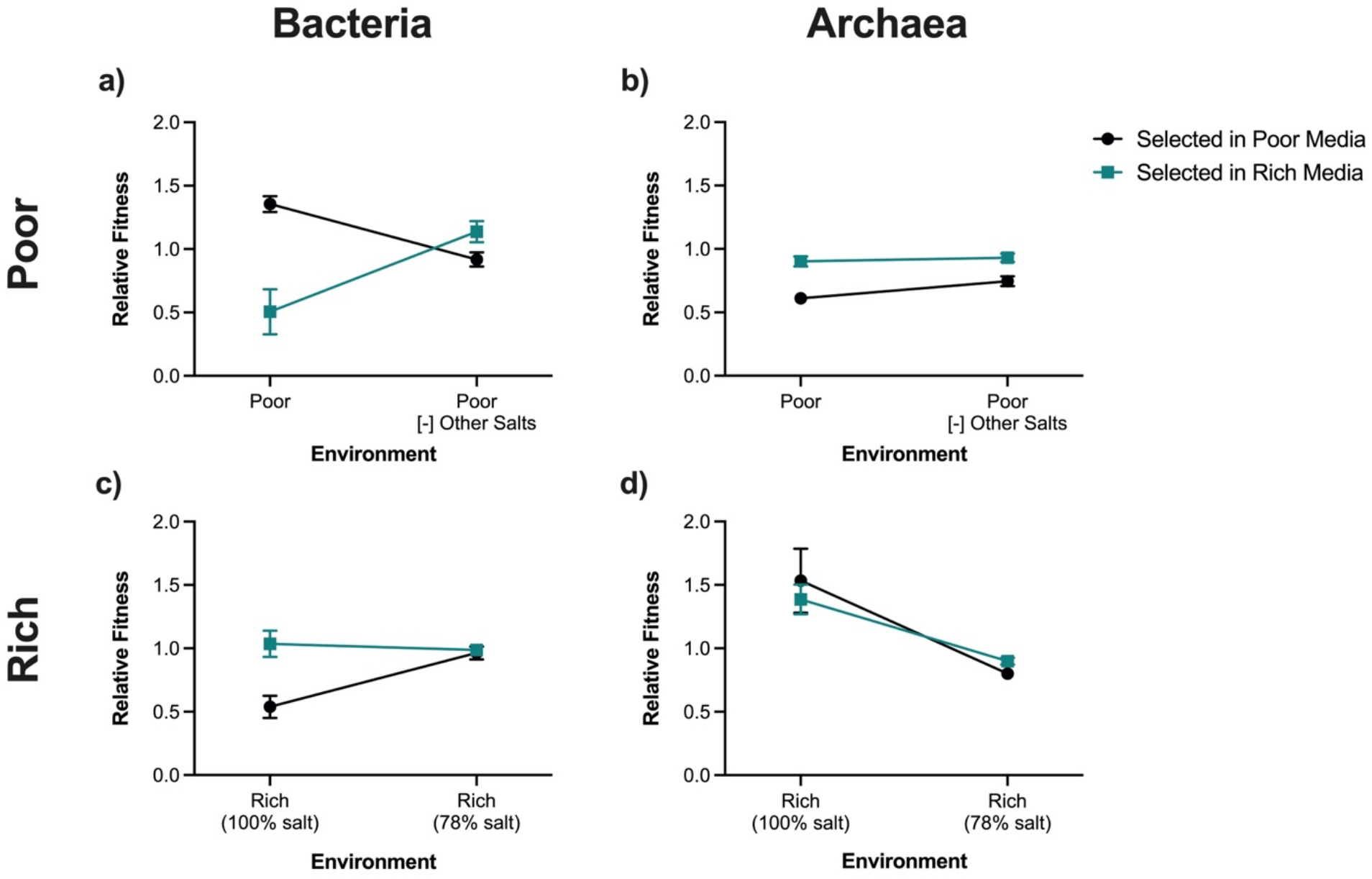
Relative fitness of bacterial and archaeal populations in poor and rich environments along salinity gradient. Fitness is relative to ancestral populations grown in each respective environment: poor media and poor media whose composition of “other salts” has been replaced by the composition present in rich media (denoted as “[-] other salts”) for both *S. ruber* (**a**) and *H. salinarum* (**b**), as well as rich media (250g NaCl [100%]) and rich media with the same salt abundance as poor media (195g NaCl [78%]) for all derived bacterial (**c**) and archaeal (**d**) populations (4 replicates each) (error bars ± SEM). The relative fitness of bacterial populations depends on selection history in poor (*p-value* = 0.01185, two-way ANOVA, Suppl. Table 24) and rich environments (*p-value* = 0.00385, two-way ANOVA, Suppl. Table 22), with a significant interaction observed between selection history and salt abundance in both environments (poor: *p-value* = 0.00030, Suppl. Table 24; rich: *p-value* = 0.00706, two-way ANOVA, Suppl. Table 22). For archaeal populations, the relative fitness of populations only differed based on selection history in poor (*p-value* = 0.00011, two-way ANOVA, Suppl. Table 25) but not rich environments (*p-value* = 0.83750, two-way ANOVA, Suppl. Table 23), with no interaction observed between selection history and salt abundance in either environment (poor: *p-value* = 0.20232, two-way ANOVA, Suppl. Table 25; rich: *p-value* = 0.32213, two-way ANOVA, Suppl. Table 23). These results indicate that selection history significantly shaped the plasticity of bacterial populations along a salinity gradient, producing a strong Genotype x Environment interaction in both poor and rich environments. The opposite is true for archaeal lines, with selection history having little to no impact on populations’ response to changing salinity.

##### Poor Environment

The relative fitness of bacterial populations selected in poor media is significantly higher in poor media compared to poor media with fewer salts (*p-value* = 0.002, one-way ANOVA, Suppl. Table 20) and vice versa for populations selected in rich media (*p-value* = 0.0178, one-way ANOVA, Suppl. Table 20), where relative fitness is higher when fewer salts are present (**Fig. 8a**). This response is intuitive, given each derived population exhibits a higher fitness in the media whose salinity corresponds with its selective environment. For archaeal lines, however, no significant difference in relative fitness is observed between environments for both populations selected in poor media (*p-value* = 0.0699, one-way ANOVA, Suppl. Table 21) and rich media (*p-value* = 0.5922, one-way ANOVA, Suppl. Table 22) (**Fig. 8b**). Hence, a strong Genotype x Environment interaction emerged in response to selection in bacterial populations, whereas selection history had little impact on archaeal fitness along this salinity gradient.

##### Rich Environment

The relative fitness of bacterial populations in the high-resource environments depends on treatment (i.e. selection history) (*p-value* = 0.0038, two-way ANOVA, Suppl. Table 23) and environment (*p-value* = 0.0242, two-way ANOVA, Suppl. Table 23), with the effects of the environment changing depending on the treatment (*p-value* = 0.0071, two-way ANOVA, Suppl. Table 23) (**Fig. 8c**). This indicates a similar Genotype x Environment interaction as observed in the poor environments, where populations selected in poor media have a higher relative fitness when salt concentrations are equivalent to their selective environment. The relative fitness of archaeal populations likewise depends on the environment (*p-value* = 0.0004, two-way ANOVA, Suppl. Table 24) but not treatment (*p-value* = 0.8375, two-way ANOVA, Suppl. Table 24), indicating that all populations achieve a greater fitness in environments with higher salinity, regardless of selection history (**Fig. 8d**).

Together, these results demonstrate that selection had little to no impact on archaeal plasticity with respect to salinity. Meanwhile, the niche breadth of bacterial populations appears to have evolved in response to the salt concentrations of their selective media. Combined with previous observations along resource gradients, these results imply that bacterial niche breadth evolution is multidimensional (i.e. observed across resource and salt levels) while shifts in archaeal niche breadth appear to be mostly univariate (i.e. observed across resource gradients only).

## IV. Discussion

Microbial life adapts to a confluence of physiochemical stressors in the landscape of extreme environments. The pleiotropic consequences of their adaptation is central to understanding patterns of diversification and resilience to environmental change, yet the nature of these tradeoffs remains largely unexplored. In particular, while niche breadth evolution over one niche axis has been investigated in a variety of systems (reviewed in Sexton et al. 2017), the correlation among different niche axes is rarely explored empirically (Carscadden et al. 2020; Bebber and Chaloner 2022), particularly among extremophiles. In this study, we used experimental evolution with a halophilic archaeon (*Halobacterium salinarum*) and bacterium (*Salinibacter ruber*) in two selective environments, allowing the investigation of niche breadth evolution generally (within-taxa), universally (between-taxa), and along a range of environmental axes. Our study therefore informs longstanding questions about how the shape and width of a species niche breadth changes in response to selection.

### Generality: Selection corresponds with significant fitness changes in non-selective environments

Models of ecological specialization often expect adaptation in one environment to correspond with fitness reduction in others (Futuyma and Moreno 1988; Bono et al. 2017; Chavhan et al. 2021). Alternatively, specialization can emerge without associated trade-offs (Whitlock 1996; Bebber and Chaloner 2022) or even lead to fitness gains in new environments (Lee et al. 2009; Jerison et al. 2020). In this study, we find evidence for both outcomes of selection, with tradeoffs generally emerging in bacterial populations and corresponding improvements observed for archaeal populations selected in poor media.

#### Rapid emergence of fitness tradeoffs in bacterial populations

Following 60 generations of selection in rich and poor environments, we observed a reduction in fitness for all bacterial populations grown in their non-selected environment (**Fig. 3**). The appearance of these tradeoffs was general among bacterial populations, emerging for populations selected in both rich and poor environments and extending across a range of resources (**Fig. 6**). While fitness tradeoffs have long been hypothesized as an adaptive cost, they are rarely demonstrated empirically (Bono et al. 2017; Chavhan et al. 2021) nor generally across replicates, given the influence of chance (Bennett and Lenski 2007; Jerison et al. 2020). Moreover, these tradeoffs emerged quickly, appearing after just 10 transfers (∼ 60 generations) in each media, in contrast with estimates for beneficial mutations typically requiring ∼ 250 generations to rise to majority (Lenski 2017; Lenski and Travisano 1994). This rapid change observed among bacterial populations may be attributed to their halophilic nature, given theoretical expectations that species with narrower niche breadths may require less time to fix beneficial mutations (Whitlock 1996).

Recent experimental work with other halophilic strains reflects this prediction, where populations selected with environmental stressors experienced reduced growth rates in non-extreme conditions, although changes weren’t monitored as early as they were here (Bartha 2022).

Interestingly, the fitness reduction observed in non-selected environments does not exhibit the quantitative association predicted by Levins’ principle of allocation (Levins 1968), which expects adaptation and its associated tradeoffs to match in magnitude. While the growth of poor-selected populations improved in the poor environment compared to ancestors, a clear trade-off emerged for rich-selected populations in poor media regardless of improvement in the rich environment. A lack of correlation between tradeoffs and the degree of adaptation aligns well with previous experimental results with non-extremophiles in which such associations appear to be random (Bennett and Lenski 2007; Chavhan et al. 2021). Nevertheless, fitness reductions in novel environments were generally observed across bacterial populations.

#### Archaeal populations improve fitness in novel environments

In contrast with bacterial treatments, selection yielded pleiotropic improvements among archaeal populations. However, fitness gains were not general across treatments. When comparing growth in the two selected environments, improvements were only observed for populations grown in rich media (**Fig. 3c**). This is true across intermediate and high-resource environments, where the fitness of selected populations was greater than ancestors grown between 5 and 10 grams of yeast extract but no difference was measured among populations at low resources (1 – 3 g of yeast extract) (**Fig. 6b**). In particular, selection in poor media led to the most significant fitness gains at intermediate resources compared to ancestors (**Fig. 6b**). Since previous studies have found that *H. salinarum* reaches a growth optimum at a range of salinities that encompasses both the rich and poor medias (Valentine 2007; Patil et al. 2023), we hypothesize that the low resources (rather than low salinities) in the poor media drove this response. The dip in fitness at low resources for ancestral populations also suggests that resource scarcity in the poor environment constituted a stronger selective pressure compared to the rich environment, possibly eliciting the greater corresponding change. This is consistent with previous experimental work with *H. salinarum* where most mutations following propagation at varying salinities were not associated with halotolerance (Bartha 2022).

Similar to bacterial populations where the magnitude of adaptation did not match corresponding tradeoffs, pleiotropic improvements were observed for archaeal populations regardless of fitness gains in their selected environment. This indicates that the niche breadth of these halophiles can rapidly shift even in the absence of an adaptive response. Since most studies of halophilic archaea are either comparative (Stan-Lotter and Fendrian 2015) or focus solely on salinity tolerance (Sabet 2009), our results are among the first to demonstrate the rapid emergence of fitness improvements in non-selected environments. Future work should disentangle the possible mechanisms underlying such niche expansions.

### Universality: Niche breadth evolution diverges in shape but not absolute width

A species’ niche breadth can be characterized both by the height of the fitness curve within an environmental gradient and the width of this curve defining its fundamental limits. In this study, we observe divergent shifts in the *shape* of fitness curves across taxa; selection generally resulted in tradeoffs for bacterial populations versus fitness increases for archaeal populations (**Fig. 6**). At the absolute edge of the niche, however, changes in niche *width* were parallel (**Fig. 7**). In particular, where no growth was observed among ancestral populations (at low-resources, 195 g NaCl, with 2.5 g of tryptone), all selected populations gained the ability to grow (**Fig. 7**). Selection in poor media led to the biggest fitness increases in both cases, expanding the absolute niche width for all bacterial and archaeal populations. This parallelism occurred across these low-resource conditions, where selected populations exhibited similar shifts in fitness relative to ancestors, regardless of taxa.

The degree of parallelism or divergence among populations’ response to selection appears to be correlated with their ancestral state. The absolute fitness of both archaeal and bacterial ancestors were similar among low-resource conditions, and their evolutionary responses were subsequently alike (**Fig. 7**). Likewise, the ancestral fitness curves along a gradient of resources were highly disparate among taxa, possibly explaining their divergent responses (**Fig. 6**). In particular, the fitness of bacterial ancestors across this gradient aligns with expectations for a specialist population: high fitness measured among intermediate resources which tapered at each extreme (**Fig. 6a**). Archaeal ancestors were comparatively generalist in nature; the curve is more flat, with less extreme deviations among high and low resources (**Fig. 6b**). This difference indicates that preexisting variability in niche breadth may significantly affect adaptation in novel environments – a factor often overlooked in comparative studies where the ancestral state is unknown (von Meijenfeldt et al. 2023) or studies focused on an extreme environmental axis (He et al. 2023; Vauclare et al. 2020).

One indication that the preexisting variability in fitness curves shaped niche breadth evolution in these populations is that the two species are otherwise remarkably similar. Despite being divergent phylogenetically, *H. salinarum* and *S. ruber* converge physiologically, with different genes yielding similar phenotypes (Oren 2013). Lateral transfer among *Halobacteriaceae* and *S. ruber* has also led to shared genes and gene clusters whose effects span salt adaptation and cell biology generally (Oren et al. 2004; Mongodin et al. 2005). While these modular adaptive elements have led to phenotypic resemblance among the species, in this study we document ancestral differences in niche breadth that have not previously been observed. Correlations among ancestral niche breadth and responses to selection suggest that knowledge of prior plasticity may aid predictions of adaptation in novel environments, as has been suggested (Schaum and Collins 2014; Ghalambor et al. 2015).

Our results may also have implications for the ubiquity yet relatively low abundance of Archaea found in microbial communities across a range of environments (Baker et al. 2020; Bates et al. 2011). Previous work suggests that the distribution of generalist and specialist microbes may be counterintuitive; microbial generalists exploit only a small part of their wider potential niche, whereas specialists fill their potential niche more effectively, leading to a more limited spatial distribution among generalists compared to specialists (Carbonero et al. 2014). If this is the case, the global distribution patterns of Archaea are indicative of microbial generalists, which is consistent with the generalist-like niche breadth observed here for ancestral populations of *H. salinarum* (**Fig. 6b**). By contrast, a specialist ancestral state corresponded with rapid adaptation and the emergence of fitness tradeoffs for bacterial populations selected in rich and poor media, respectively. While we do not observe a difference in the absolute width of each species’ niche (i.e. their potential niche), the evolution of their niche breadth within their potential niche diverged significantly according to ancestral differences.

### Dimensionality: Selective consequences differ across niche dimensions

The concept of the niche in ecology has been integral yet controversial over the last century (Grinnell 1917; Elton 1927; Hutchinson 1957; Blonder et al. 2014; Carscadden et al. 2020; Chase and Leibold 2003). In particular, the multidimensional nature of niche breadth evolution remains unclear (Bebber and Chaloner 2022). Here, we explored the fundamental niche (i.e. devoid of biotic interactions), using an experimental approach to isolate changes across environmental axes. We asked: Are the adaptive consequences of selection the same across niche dimensions?

#### Bacterial niche breadth evolution is multidimensional

We observe changes across niche dimensions for bacterial populations selected in each environment. Selection in rich media led to fitness improvements across a range of intermediate and high resources (**Fig. 6a**), as well as at low resources when the concentration of “other salts” is equivalent to those present in their selected media (**Fig. 8a**). However, no change was observed along a salinity gradient (i.e. abundance of NaCl) at high resources (**Fig. 8c**), and the effect of salt on selected populations was generally context-dependent, occasionally leading to tradeoffs depending on resource levels (**Fig. 7a**). Likewise, populations selected in poor media exhibited fitness tradeoffs across a range of novel resource levels (**Fig. 6a**), as well as in response to the absence of “other salts” that were present in their selected environment (**Fig. 8c**). This response is reversed when these salts are included, indicating adaptation in response to salt abundances (**Fig. 8a**). The same adaptive consequences are observed along a gradient of NaCl in high-resources (**Fig. 8c**), suggesting that both axes of salinity shaped niche breadth evolution. Similar to rich-selected populations, however, the effects of salt on poor-selected populations is context-dependent (**Fig. 7a**). Altogether, bacterial niche breadth evolution appears to be multidimensional (i.e. observed across resource and salt levels), often leading to the same associated tradeoffs across niche dimensions.

The abundance and diversity of Bacteria often exceeds Archaea in moderate conditions, yet archaeal species tend to outcompete bacterial lineages in the most saline environments (i.e. 20 – 25% salt) (Oren 2002; Oren 2024). Among the reasons for the success of Archaea in these environments is a lipid-membrane which is less permeable to ions, reducing the amount of energy lost while maintaining chemiosmotic potential (Yamauchi et al. 1993; Mathai et al. 2001). Meanwhile, Bacteria are thought to be capable of undergoing radical evolutionary change, enabling metabolic diversification into numerous niches (Valentine 2007). In this study, we observe the rapid emergence of Genotype x Environment interactions among bacterial populations, providing evidence for the ability of *S. ruber* to quickly respond to a variety of selective pressures.

While *S. ruber* has many archaeal-like qualities which permit its coexistence with *H. salinarum* in such a saline environment (Anton et al. 2002), we find that it retains a high degree of adaptability indicative of other bacterial taxa.

#### Archaeal niche breadth primarily shifts across resource axis

As discussed, selection among archaeal populations corresponded with fitness improvements along a resource gradient (**Fig. 6b**) and little to no difference across varying salinities (**Fig. 8bd**). For instance, both selected populations benefited from higher salt concentrations in rich media, regardless of their selected environment (**Fig. 8d**). This result indicates that salinity was not where selection was operating, which led to univariate shifts in niche breadth. We hypothesize that archaeal niche breadth evolution was primarily observed across a resource gradient because *H. salinarum* was already near a fitness optimum in regards to salt stress. Previous work has found that archaeal lineages tend to be better-suited for stressful conditions, such as high salinity, acidity, or temperatures (Van De Vossenberg et al. 1998; Reed et al. 2013; Saralov 2019). It is therefore possible that the primary selective pressure governing prior evolution of *H. salinarum* was chronic energy stress (Valentine 2007) and thus the driver in this experiment was the makeup of other resources in the media (consistent with Bartha 2022). Our findings also demonstrate that the pleiotropic consequences of selection may not be the same across niche dimensions, which largely deviates from the multidimensional shifts we measured for bacterial lines. This divergence in dimensionality underscores the complexity of microbial niche breadth evolution, even for comparisons among highly convergent species.

This complexity aligns with previous experimental work, which has largely found inconsistency in the emergence of tradeoffs among replicated populations (Rodríguez-Verdugo et al. 2014; Jerison et al. 2020). Here, we find clarity by leveraging a comparative experimental approach, where we find that ancestral niche breadth appears to underlie instances of divergence versus parallelism during subsequent evolution. Documenting the predictive power of ancestral variability is only possible given this experimental design: inclusion of two taxa, selected in two environments, measured across multiple niche dimensions. Our results also highlight the utility in incorporating extremophilic species – particularly from the less-studied Archaea domain – into experimental studies of niche evolution.

## V. Conclusion

The nature of adaptation across several environmental axes is central to understanding patterns of diversification. Recently, an increasing interest in life’s limits has led to the characterization of microbial communities in a variety of extreme conditions. Key to investigating adaptation within these environments, however, is the exploration of corresponding fitness tradeoffs and their effects on niche breadth. Here, we use experimental evolution to investigate pleiotropic consequences of selection in rich and poor environments for a halophilic archaeon (*Halobacterium salinarum*) and bacterium (*Salinibacter ruber*), illustrating their divergence in niche breadth shape but not width. In doing so, this study is the first to demonstrate rapid niche breadth evolution of halophilic species across multiple niche dimensions. We find that the preexisting variability in fitness curves for each species not only shifts as a consequence of selection but also helps provide a predictive lens for anticipating future trends.

## Acknowledgments

The authors thank Valerie Aguirre and Sonita Nhep for their assistance with laboratory work, Susana De La Torre-Zavala for providing the laboratory strain of *H. salinarum*, and members of the Travisano lab for comments on an early draft of the manuscript.

## Author contributions

Conceptualization: M.K., N.O.M-C., M.T.

Methodology: M.K., N.O.M-C., C.S., M.T.

Investigation: M.K., N.O.M-C., C.S.

Formal analysis: M.K., N.O.M-C., M.T.

Visualization: M.K., N.O.M-C., C.S., M.T. Funding acquisition: M.K., N.O.M-C., M.T. Writing – original draft: M.K., N.O.M-C.

Writing – review and editing: M.K., N.O.M-C. C.S., M.T. Supervision: M.K., N.O.M-C., C.S., M.T.

## Data and materials availability

All raw data presented in this paper is archived on Zenodo [Data set], available at: https://zenodo.org/records/13787562.

