## Supplemental Tables 1-26 for "Experimental evolution of halophiles: rapid divergence along a multidimensional niche"

**Suppl. Table 1.** Media composition for the “poor” and “rich” environments.

|  | Components | Poor environment (g/L) | Rich environment (g/L) |
| --- | --- | --- | --- |
| Salts | NaCl | 195 | 250 |
| Other salts | MgSO_4_ 7H_2_O | 49.5 | 10 |
|  | KCl | 5 | 5 |
|  | CaCl_2_ 2H_2_O | 1.25 | 0.2 |
|  | MgCl_2_ 6H_2_O | 34.6 | - |
|  | NaBr | 0.625 | - |
|  | NaHCO_3_ | 0.25 | - |
| Resources | Yeast Extract | 1 | 10 |
|  | Tryptone | - | 2.5 |

| **Suppl. Table 2.** Analysis of Covariance of population growth (OD_600_) over time for population selection history (Treatment) grown in rich and poor media (Media). | | | | | |
| --- | --- | --- | --- | --- | --- |
| **Source** | **DF** | **Sum of Squares** | **Mean Square** | **F Ratio** | **Prob > F** |
| *Media* | 1 | 73.679243 |  | 253.7066 | <0.0001 * |
| *Domain[Treatment]* | 3 | 0.853146 |  | 0.9792 | 0.4031 |
| *Time* | 1 | 16.172400 |  | 55.6879 | <0.0001 * |
| *Treatment* | 2 | 0.810714 |  | 1.3958 | 0.2496 |
| Model | 7 | 75.40407 | 10.7720 | 37.0923 | <0.0001 * |
| Error | 245 | 71.15076 | 0.2904 |  |  |
| C. Total | 252 | 146.55482 |  |  |  |

| **Suppl. Table 3.** Analysis of Covariance of population growth (OD_600_) over time for all bacterial populations grown in rich media (selection history denoted as Treatment). | | | | | |
| --- | --- | --- | --- | --- | --- |
| **Source** | **DF** | **Sum of Squares** | **Mean Square** | **F Ratio** | **Prob > F** |
| *Time* | 1 | 29.373454 |  | 295.2866 | <0.0001 * |
| *Treatment* | 2 | 5.604439 |  | 28.1703 | <0.0001 * |
| *Treatment * Time* | 2 | 0.227611 |  | 1.1441 | 0.3263 |
| Model | 5 | 36.411424 | 7.28228 | 73.2076 | <0.0001 * |
| Error | 53 | 5.272143 | 0.09947 |  |  |
| C. Total | 58 | 41.683567 |  |  |  |

| **Suppl. Table 4.** Analysis of Covariance of population growth (OD_600_) over time for all bacterial populations grown in poor media (selection history denoted as Treatment). | | | | | |
| --- | --- | --- | --- | --- | --- |
| **Source** | **DF** | **Sum of Squares** | **Mean Square** | **F Ratio** | **Prob > F** |
| *Time* | 1 | 0.71506953 |  | 104.1932 | <0.0001 * |
| *Treatment* | 2 | 0.38252137 |  | 27.8687 | <0.0001 * |
| *Treatment * Time* | 2 | 0.05946033 |  | 4.3320 | 0.0171 * |
| Model | 5 | 1.1570512 | 0.232410 | 33.7189 | <0.0001 * |
| Error | 66 | 0.4529528 | 0.006863 |  |  |
| C. Total | 71 | 1.6100040 |  |  |  |

| **Suppl. Table 5.** Analysis of Covariance of population growth (OD_600_) over time for all archaeal populations grown in rich media (selection history denoted as Treatment). | | | | | |
| --- | --- | --- | --- | --- | --- |
| **Source** | **DF** | **Sum of Squares** | **Mean Square** | **F Ratio** | **Prob > F** |
| *Time* | 1 | 36.825639 |  | 371.0370 | <0.0001 * |
| *Treatment* | 2 | 0.835844 |  | 4.2108 | 0.0205 * |
| *Treatment * Time* | 2 | 0.591096 |  | 2.9778 | 0.0602 |
| Model | 5 | 38.175024 | 7.63500 | 76.9265 | <0.0001 * |
| Error | 49 | 4.863279 | 0.09925 |  |  |
| C. Total | 54 | 43.038303 |  |  |  |

| **Suppl. Table 6.** Analysis of Covariance of population growth (OD_600_) over time for all archaeal and bacterial populations (Domain) grown in rich media (selection history denoted as Treatment). | | | | | |
| --- | --- | --- | --- | --- | --- |
| **Source** | **DF** | **Sum of Squares** | **Mean Square** | **F Ratio** | **Prob > F** |
| *Time* | 1 | 68.222550 |  | 647.1385 | <0.0001 * |
| *Treatment* | 2 | 2.225502 |  | 10.5552 | <0.0001 * |
| *Domain[Treatment]* | 3 | 3.965152 |  | 12.5374 | <0.0001 * |
| Model | 6 | 74.452732 | 12.4088 | 117.7060 | <0.0001 * |
| Error | 108 | 11.3855562 | 0.1054 |  |  |
| C. Total | 114 | 85.838295 |  |  |  |

| **Suppl. Table 7.** Analysis of Covariance of population growth (OD_600_) over time for all archaeal and bacterial populations (Domain) grown in poor media (selection history denoted as Treatment). | | | | | |
| --- | --- | --- | --- | --- | --- |
| **Source** | **DF** | **Sum of Squares** | **Mean Square** | **F Ratio** | **Prob > F** |
| *Time* | 1 | 1.3860001 |  | 175.6575 | <0.0001 * |
| *Treatment* | 2 | 0.0982474 |  | 6.2258 | 0.0026 * |
| *Domain[Treatment]* | 3 | 0.6883728 |  | 29.0808 | <0.0001 * |
| Model | 6 | 2.1512789 | 0.358546 | 45.4411 | <0.0001 * |
| Error | 131 | 1.0336368 | 0.007890 |  |  |
| C. Total | 137 | 3.1849157 |  |  |  |

| **Suppl. Table 8.** Analysis of Variance of optical densities (OD_600_) after 5 days of growth in poor media for archaeal populations selected in poor media compared to predicted fitness of co-cultures. | | | | | |
| --- | --- | --- | --- | --- | --- |
| **Source** | **DF** | **Sum of Squares** | **Mean Square** | **F Ratio** | **Prob > F** |
| Treatment | 1 | 0.02252503 | 0.022525 | 9.5465 | 0.0214 * |
| Error | 6 | 0.01415702 | 0.002360 |  |  |
| C. Total | 7 | 0.03668205 |  |  |  |

| **Suppl. Table 9.** Analysis of Variance of optical densities (OD_600_) after 5 days of growth in poor media for archaeal populations selected in poor media compared to fitness of experimental co-cultures. | | | | | |
| --- | --- | --- | --- | --- | --- |
| **Source** | **DF** | **Sum of Squares** | **Mean Square** | **F Ratio** | **Prob > F** |
| Treatment | 1 | 0.01003236 | 0.010032 | 2.3477 | 0.1764 |
| Error | 6 | 0.02563958 | 0.004273 |  |  |
| C. Total | 7 | 0.03567194 |  |  |  |

| **Suppl. Table 10.** Analysis of Variance of absolute fitness for archaeal populations grown for 5 days in three different media compositions. | | | | | |
| --- | --- | --- | --- | --- | --- |
| **Source** | **DF** | **Sum of Squares** | **Mean Square** | **F Ratio** | **Prob > F** |
| Media | 2 | 138.09000 | 69.0450 | 1395.495 | <0.0001 * |
| Error | 9 | 0.44529 | 0.0495 |  |  |
| C. Total | 11 | 138.53530 |  |  |  |

| **Suppl. Table 11.** Analysis of Variance of absolute fitness bacterial populations grown for 5 days across a gradient of yeast extract abundances (Yeast Extract) (selection history denoted as Treatment). | | | | | |
| --- | --- | --- | --- | --- | --- |
| **Source** | **DF** | **Sum of Squares** | **Mean Square** | **F Ratio** | **Prob > F** |
| *Yeast Extract* | 5 | 243.84501 |  | 63.5382 | <0.0001 * |
| *Treatment[Yeast Extract]* | 12 | 71.99707 |  | 7.8167 | <0.0001 * |
| Model | 17 | 315.84209 | 18.5789 | 24.2054 | <0.0001 * |
| Error | 54 | 41.44789 | 0.7676 |  |  |
| C. Total | 71 | 357.28997 |  |  |  |

| **Suppl. Table 12.** Analysis of Variance of absolute fitness for archaeal populations grown for 5 days across a gradient of yeast extract abundances (Yeast Extract) (selection history denoted as Treatment). | | | | | |
| --- | --- | --- | --- | --- | --- |
| **Source** | **DF** | **Sum of Squares** | **Mean Square** | **F Ratio** | **Prob > F** |
| *Yeast Extract* | 5 | 188.40614 |  | 371.7461 | <0.0001 * |
| *Treatment[Yeast Extract]* | 12 | 65.20694 |  | 53.6085 | <0.0001 * |
| Model | 17 | 253.61307 | 14.9184 | 147.1784 | <0.0001 * |
| Error | 54 | 5.47359 | 0.1014 |  |  |
| C. Total | 71 | 259.08667 |  |  |  |

| **Suppl. Table 13.** Analysis of Variance of relative fitness for all populations selected in poor media grown across a gradient of yeast extract abundances, for both species (Domain). | | | | | |
| --- | --- | --- | --- | --- | --- |
| **Source** | **DF** | **Sum of Squares** | **Mean Square** | **F Ratio** | **Prob > F** |
| Domain | 1 | 2.4403693 | 2.44037 | 52.9365 | <0.0001 * |
| Error | 46 | 2.1205958 | 0.04610 |  |  |
| C. Total | 47 | 4.5609651 |  |  |  |

| **Suppl. Table 14.** Analysis of Variance of relative fitness for all populations selected in rich media grown across a gradient of yeast extract abundances, for both species (Domain). | | | | | |
| --- | --- | --- | --- | --- | --- |
| **Source** | **DF** | **Sum of Squares** | **Mean Square** | **F Ratio** | **Prob > F** |
| Domain | 1 | 0.1274128 | 0.127413 | 2.5815 | 0.1150 |
| Error | 46 | 2.2703818 | 0.049356 |  |  |
| C. Total | 47 | 2.3977946 |  |  |  |

| **Suppl. Table 15.** Analysis of Variance of absolute fitness for ancestral populations grown for 5 days across a gradient of yeast extract abundances (Yeast Extract), for both species (Domain). | | | | | |
| --- | --- | --- | --- | --- | --- |
| **Source** | **DF** | **Sum of Squares** | **Mean Square** | **F Ratio** | **Prob > F** |
| *Domain[Yeast Extract]* | 6 | 29.702470 |  | 84.1052 | <0.0001 * |
| *Yeast Extract* | 5 | 89.470955 |  | 304.0141 | <0.0001 * |
| Model | 11 | 119.17343 | 10.8339 | 184.0638 | <0.0001 * |
| Error | 36 | 2.11895 | 0.0589 |  |  |
| C. Total | 47 | 121.29238 |  |  |  |

| **Suppl. Table 16.** Linear regression analysis of absolute fitness of archaeal ancestors grown across a gradient of yeast extract abundances (Yeast Extract). | | | | |
| --- | --- | --- | --- | --- |
| **Coefficients** |  |  |  |  |
|  | *Estimate* | *Std. Error* | *t Ratio* | *Prob>\|t\|* |
| *(Intercept)* | 3.3556283 | 0.240797 | 13.94 | <0.0001 * |
| *Yeast Extract* | 0.3145503 | 0.029076 | 10.82 | <0.0001 * |
| *Yeast Extract * Yeast Extract* | -0.039633 | 0.011372 | -3.49 | 0.0022 * |
| Adj. R^2^:0.865323, df = 3 | | | | |

| **Suppl. Table 17.** Linear regression analysis of absolute fitness of bacterial ancestors grown across a gradient of yeast extract abundances (Yeast Extract). | | | | |
| --- | --- | --- | --- | --- |
| **Coefficients** |  |  |  |  |
|  | *Estimate* | *Std. Error* | *t Ratio* | *Prob>\|t\|* |
| *(Intercept)* | 5.3880676 | 0.462827 | 11.64 | <0.0001 * |
| *Yeast Extract* | 0.2946295 | 0.055885 | 5.27 | <0.0001 * |
| *Yeast Extract * Yeast Extract* | -0.140325 | 0.021857 | -6.42 | <0.0001 * |
| Adj. R^2^:0.784271, df = 3 | | | | |

| **Suppl. Table 18.** Analysis of Variance of absolute fitness for all populations grown at varying abundances of tryptone and NaCl (selection history denoted as Treatment). | | | | | |
| --- | --- | --- | --- | --- | --- |
| **Source** | **DF** | **Sum of Squares** | **Mean Square** | **F Ratio** | **Prob > F** |
| *Treatment* | 5 | 0.684042 |  | 2.2118 | 0.0615 |
| *Tryptone[Treatment]* | 6 | 16.276527 |  | 43.8568 | <0.0001 * |
| *Salt[Treatment]* | 6 | 33.080993 |  | 89.1362 | <0.0001 * |
| *Tryptone*Salt* | 1 | 24.302548 |  | 392.8969 | <0.0001 * |
| Model | 18 | 74.344109 | 4.13023 | 66.7730 | <0.0001 * |
| Error | 77 | 4.762817 | 0.06185 |  |  |
| C. Total | 95 | 79.106926 |  |  |  |

| **Suppl. Table 19.** Analysis of Variance of relative fitness for bacterial populations selected in poor media, grown in poor media and poor media without “other salts” present (Media). | | | | | |
| --- | --- | --- | --- | --- | --- |
| **Source** | **DF** | **Sum of Squares** | **Mean Square** | **F Ratio** | **Prob > F** |
| Media | 1 | 0.38202064 | 0.382021 | 27.2817 | 0.0020 * |
| Error | 6 | 0.08401700 | 0.014003 |  |  |
| C. Total | 7 | 0.46603764 |  |  |  |

| **Suppl. Table 20.** Analysis of Variance of relative fitness for bacterial populations selected in rich media, grown in poor media and poor media without “other salts” present (Media). | | | | | |
| --- | --- | --- | --- | --- | --- |
| **Source** | **DF** | **Sum of Squares** | **Mean Square** | **F Ratio** | **Prob > F** |
| Media | 1 | 0.7997886 | 0.799789 | 10.4512 | 0.0178 * |
| Error | 6 | 0.4591563 | 0.076526 |  |  |
| C. Total | 7 | 1.2589449 |  |  |  |

| **Suppl. Table 21.** Analysis of Variance of relative fitness for archaeal populations selected in poor media, grown in poor media and poor media without “other salts” present (Media). | | | | | |
| --- | --- | --- | --- | --- | --- |
| **Source** | **DF** | **Sum of Squares** | **Mean Square** | **F Ratio** | **Prob > F** |
| Media | 1 | 0.03153239 | 0.031532 | 5.2856 | 0.0699 |
| Error | 5 | 0.02982876 | 0.005966 |  |  |
| C. Total | 6 | 0.06136114 |  |  |  |

| **Suppl. Table 22.** Analysis of Variance of relative fitness for archaeal populations selected in rich media, grown in poor media and poor media without “other salts” present (Media). | | | | | |
| --- | --- | --- | --- | --- | --- |
| **Source** | **DF** | **Sum of Squares** | **Mean Square** | **F Ratio** | **Prob > F** |
| Media | 1 | 0.00145994 | 0.001460 | 0.3269 | 0.5922 |
| Error | 5 | 0.02232771 | 0.004466 |  |  |
| C. Total | 6 | 0.02378765 |  |  |  |

| **Suppl. Table 23.** Analysis of Variance of relative fitness for all bacterial populations grown in two high-resource environments with varying NaCl abundances (Media) (selection history denoted as Treatment). | | | | | |
| --- | --- | --- | --- | --- | --- |
| **Source** | **DF** | **Sum of Squares** | **Mean Square** | **F Ratio** | **Prob > F** |
| *Treatment* | 1 | 0.27206543 |  | 12.7494 | 0.0038 * |
| *Media* | 1 | 0.14187660 |  | 6.6486 | 0.0242 * |
| *Treatment * Media* | 1 | 0.22424502 |  | 10.5085 | 0.0071 * |
| Model | 3 | 0.63818705 | 0.212729 | 9.9688 | 0.0014 * |
| Error | 12 | 0.25607280 | 0.021339 |  |  |
| C. Total | 15 | 0.89425985 |  |  |  |

| **Suppl. Table 24.** Analysis of Variance of relative fitness for all archaeal populations grown in two high-resource environments with varying NaCl abundances (Media) (selection history denoted as Treatment). | | | | | |
| --- | --- | --- | --- | --- | --- |
| **Source** | **DF** | **Sum of Squares** | **Mean Square** | **F Ratio** | **Prob > F** |
| *Treatment* | 1 | 0.0021226 |  | 0.0443 | 0.8375 |
| *Media* | 1 | 1.2750423 |  | 26.6186 | 0.0004 * |
| *Treatment * Media* | 1 | 0.0519679 |  | 1.0849 | 0.3221 |
| Model | 3 | 1.3271964 | 0.442399 | 9.2358 | 0.0031 * |
| Error | 10 | 0.047900 | 0.047900 |  |  |
| C. Total | 13 |  |  |  |  |

| **Suppl. Table 25.** Analysis of Variance of relative fitness for all bacterial populations grown in poor media and poor media without “other salts” present (Media) (selection history denoted as Treatment). | | | | | |
| --- | --- | --- | --- | --- | --- |
| **Source** | **DF** | **Sum of Squares** | **Mean Square** | **F Ratio** | **Prob > F** |
| *Treatment* | 1 | 0.3974774 |  | 8.7812 | 0.0118 * |
| *Media* | 1 | 0.0381517 |  | 0.8429 | 0.3767 |
| *Treatment * Media* | 1 | 1.1436575 |  | 25.2661 | 0.0003 * |
| Model | 3 | 1.5792866 | 0.526429 | 11.6301 | 0.0007 * |
| Error | 12 | 0.5431733 | 0.045264 |  |  |
| C. Total | 15 | 2.1224599 |  |  |  |

| **Suppl. Table 26.** Analysis of Variance of relative fitness for all archaeal populations grown in poor media and poor media without “other salts” present (Media) (selection history denoted as Treatment). | | | | | |
| --- | --- | --- | --- | --- | --- |
| **Source** | **DF** | **Sum of Squares** | **Mean Square** | **F Ratio** | **Prob > F** |
| *Treatment* | 1 | 0.19479901 |  | 37.3490 | 0.0001 * |
| *Media* | 1 | 0.02328111 |  | 4.4637 | 0.0608 |
| *Treatment * Media* | 1 | 0.00971122 |  | 1.8619 | 0.2023 |
| Model | 3 | 0.21936619 | 0.073122 | 14.0198 | 0.0006 * |
| Error | 10 | 0.05215646 | 0.005216 |  |  |
| C. Total | 13 | 0.27152265 |  |  |  |
